# An Accessible PDMS-Based iPSC-Derived Endothelial Flow Platform for Evaluating Vascular Responses Under Physiological Shear Stress

**DOI:** 10.64898/2026.12.09.772516

**Authors:** Shani Elias-Kirma, Shir Shapiro-Filin, Abeer Abbasi, Rose Ibraheem, Adele Goldman-Pinkovich, Rotem Lapidot, Arbel Artzy-Schnirman

**Affiliations:** Applied Medical Technologies Research Center (MATRiC), Division of Research and Innovation, Rambam Health Care Campus, Haifa, 3109601, Israel; Division of Pediatric Infectious Diseases, Rambam Health Care Campus, Haifa, Israel; Faculty of Medicine, Technion - Israel Institute of Technology, Haifa, Israel; Division of Pediatric Infectious Diseases, Boston Medical Center, Massachusetts, USA; Boston University Chobanian & Avedisian School of Medicine, Boston, Massachusetts, United States

**Keywords:** *Organ-on-a-chip*, *in vitro* vascular model, laminar shear stress, vascular induced endothelial cells (viEC), PDMS, drug response, Nitric oxide production

## Abstract

Endothelial function is tightly regulated by hemodynamic forces, particularly shear stress, making physiologically relevant flow conditions essential for *in vitro* vascular models. The increasing demand for human-relevant *in vitro* models to reduce reliance on animal testing highlights the need for scalable vascular platforms that reproduce key physiological cues while remaining suitable for drug screening. However, many existing systems rely on static culture or complex microfluidic platforms that limit accessibility and reproducibility. To address this challenge, we developed an in-house polydimethylsiloxane (PDMS)-based flow device capable of generating controlled physiological shear stress in a simple, low-cost, and reproducible platform using readily available laboratory equipment. To evaluate the platform, human vascular-induced endothelial cells (viECs) derived from induced pluripotent stem cells (iPSCs) were generated using a standardized 7-day differentiation protocol. The resulting cells expressed endothelial markers, including VE-cadherin and CD34, and exhibited tube-forming capacity. Exposure to physiological shear stress (τ = 12 dyn/cm^2^) for 24 hours within the flow device induced cellular alignment and upregulation of the flow-responsive genes *NQO1* and *GCLM*. Functionally, nitric oxide (NO) production was significantly increased under flow compared with static conditions, indicating enhanced functional endothelial activity under shear stress. Furthermore, as a proof-of-concept for pharmacological application, treatment with 5μM atorvastatin further enhanced NO production, demonstrating the platform’s ability to detect pharmacological responses under physiologically relevant biomechanical conditions. Together, these results establish an accessible flow-based endothelial platform that recapitulates key vascular responses and provides a practical tool for mechanobiology studies and future drug-screening applications.

## Introduction

The vascular system plays a central role in tissue homeostasis, inflammation, and disease progression. Human-relevant vascular models are therefore important tools for disease modeling and drug discovery, with the potential to improve the predictive value of preclinical studies^1–3^. To investigate vascular mechanisms, researchers have relied on traditional *in vitro* cell culture systems^4^ and *in vivo* animal models^5^. Although animal models have enabled major advances in biomedical research, immunological, anatomical, and physiological differences between animals and humans often limit their translational relevance. Conventional *in vitro* systems mainly rely on two-dimensional (2D) cell cultures that are predominantly static and therefore fail to reproduce the physiological shear stress generated by blood flow^6^. This limitation is particularly important for endothelial cells, which are continuously exposed to blood flow *in vivo* and are highly sensitive to shear stress, a key regulator of vascular homeostasis, barrier function, inflammatory signaling, and nitric oxide production^7,8^. Consequently, static models may not accurately capture endothelial responses to physiological flow^9^, potentially contributing to poor clinical translation and underscoring the need for human-relevant experimental systems^10,11^.

To overcome these limitations, bioengineering approaches, including 3D tissue engineering, bioprinting, and *organ-on-a-chip* technologies, have emerged. *Organ-on-a-chip* systems integrate human cells within defined architectures, dynamic perfusion systems, and precisely regulated microenvironments to reproduce aspects of tissue function and deliver physiologically relevant mechanical cues^15,16^. Several vascular *organ-on-a-chip* platforms have demonstrated the importance of controlled flow in reproducing endothelial physiology and pathology^17,18^. Vivas et al.^19^ demonstrated that pathological shear stress altered endothelial morphology and barrier integrity in a PDMS-based *aneurysm-on-a-chip* model, whereas Liu et al.^20^ reported flow-induced endothelial alignment in a cardiac microfluidic platform. Despite these advances, current vascular *organ-on-a-chip* platforms still face several limitations, including complex fabrication procedures, the need for specialized equipment, and extensive expertise in microfluidic operation^16,21–23^. Beyond platform design and flow control, the choice of endothelial cell source is another critical factor in establishing physiologically relevant vascular models. Human induced pluripotent stem cell-derived endothelial cells (iPSC-ECs) have emerged as a promising cell source for vascular modeling. iPSC-ECs provide a scalable, reproducible, genetically defined, and renewable cell source that enables patient-specific disease modeling, personalized medicine, and pharmacogenetic studies^24,25^. In a recent study, Muir et al.^26^ demonstrated that iPSC-derived endothelial cells generated from diabetic patients retain patient-specific vascular phenotypes *in vitro* and can be used to evaluate differential therapeutic responses, underscoring their potential for personalized medicine and precision drug screening. Moreover, Kurokawa et al.^27^ showed that iPSC-derived endothelial cells can form stable and perfusable microvascular networks within microphysiological systems, highlighting their utility as a reproducible and scalable cell source for vascular tissue engineering and *organ-on-a-chip* applications.

To address the need for a simple, robust, accessible flow-based platform that provides controlled vascular microenvironments while remaining compatible with standard laboratory workflows, we developed a low-cost and reproducible PDMS-based flow platform capable of generating controlled physiological laminar shear stress using readily available laboratory equipment. Human viECs, a vascular endothelial cell population derived from iPSCs through a standardized differentiation protocol^28^, were used to validate the platform. The platform was evaluated for its ability to reproduce hallmark endothelial responses to physiological flow, including cellular alignment, flow-responsive gene expression, and nitric oxide production. To further demonstrate its utility for drug-screening applications, atorvastatin, a widely prescribed statin, was employed as a proof-of-concept pharmacological agent. Together, this work demonstrates an accessible flow-based endothelial platform that addresses key limitations of existing vascular flow models by combining physiological relevance and simplicity, providing a versatile tool for mechanobiology studies and future drug-screening applications.

## Results and Discussion

### Differentiation and Functional Validation of viECs

Healthy iPSC-derived endothelial cells (viECs) were differentiated using a 7-day small molecule-based protocol^28^, Brightfield imaging revealed progressive morphological changes during differentiation, including mesoderm induction (days 1-3) and the formation of island-like structures (days 4-7) (Figure 1a). On day 7, cells were purified by binding-based selection for PECAM-1 (CD31) and VE-cadherin (CD144), followed by expansion and cryopreservation or passaging for subsequent experiments.

**Figure 1.**
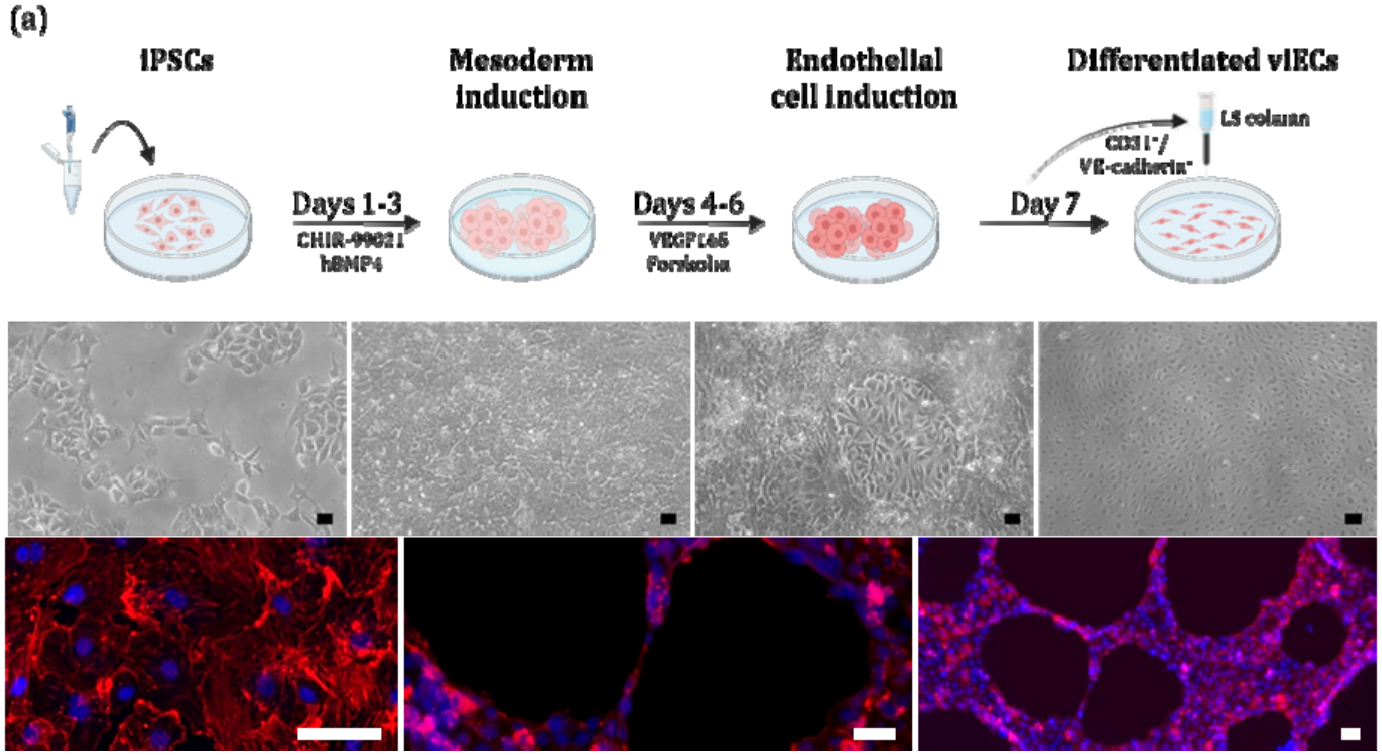
Differentiation and Functional Validation of iPSC-derived viECs. **(a)** Schematic overview and representative brightfield images of the 7-day differentiation protocol, including mesoderm induction, endothelial cell induction, and CD31^+^/ VE-cadherin^+^ MACS sorting. **(b)** Formation of vascular-like networks in a tube formation assay, confirming the endothelial identity of viECs. **(c)** RT-PCR analysis of endothelial marker expression (*CD34, VE-cadherin*) in viECs relative to iPSCs Scale bar for all images: 50 μm.

To assess endothelial functionality, viECs were subjected to a tube formation assay. While cells cultured on standard plates showed no organized structures, those seeded on Matrigel formed tube-like networks within 24 h, supporting their angiogenic potential (Figure 1b). RT-PCR analysis further demonstrated increased expression of CD34 and VE-cadherin in viECs compared with parental iPSCs (data not shown), supporting their endothelial identity.

### PDMS-Based Flow Device for Applying Physiological Shear Stress

We developed an in-house PDMS-based flow device designed to provide controlled physiological shear stress using readily available laboratory equipment. Inspired by Abutaleb and Truskey^28^, the device consists of a main compartment divided into a rectangular cell chamber located at the center (chamber dimensions are detailed in the Supplementary Information) and two reservoirs positioned on either side of the chamber. The negative mold was fabricated in-house using stereolithography-based 3D printing. Achieving the desired shear stress and fully developed laminar flow within the model requires careful consideration of specific parameters, including model dimensions, channel width-to-height ratio, and flow rate, in accordance with the conditions described by Abutaleb and Truskey^28^. This negative mold served as the master template for PDMS casting, after which the PDMS structure was bonded to a glass slide to seal the cell chamber and reservoirs from below. The fabrication process is illustrated in Figure 2a, and the fully assembled flow device is shown in Figure 2b. Following assembly, viECs were seeded into the cell chamber (Figure 2a) and allowed to recover and adhere for 24 h, as shown in Figure 2c. At the time of seeding, the cells exhibited a rounded morphology; however, within 2 h, they appeared to have attached to the glass surface.

**Figure 2.**
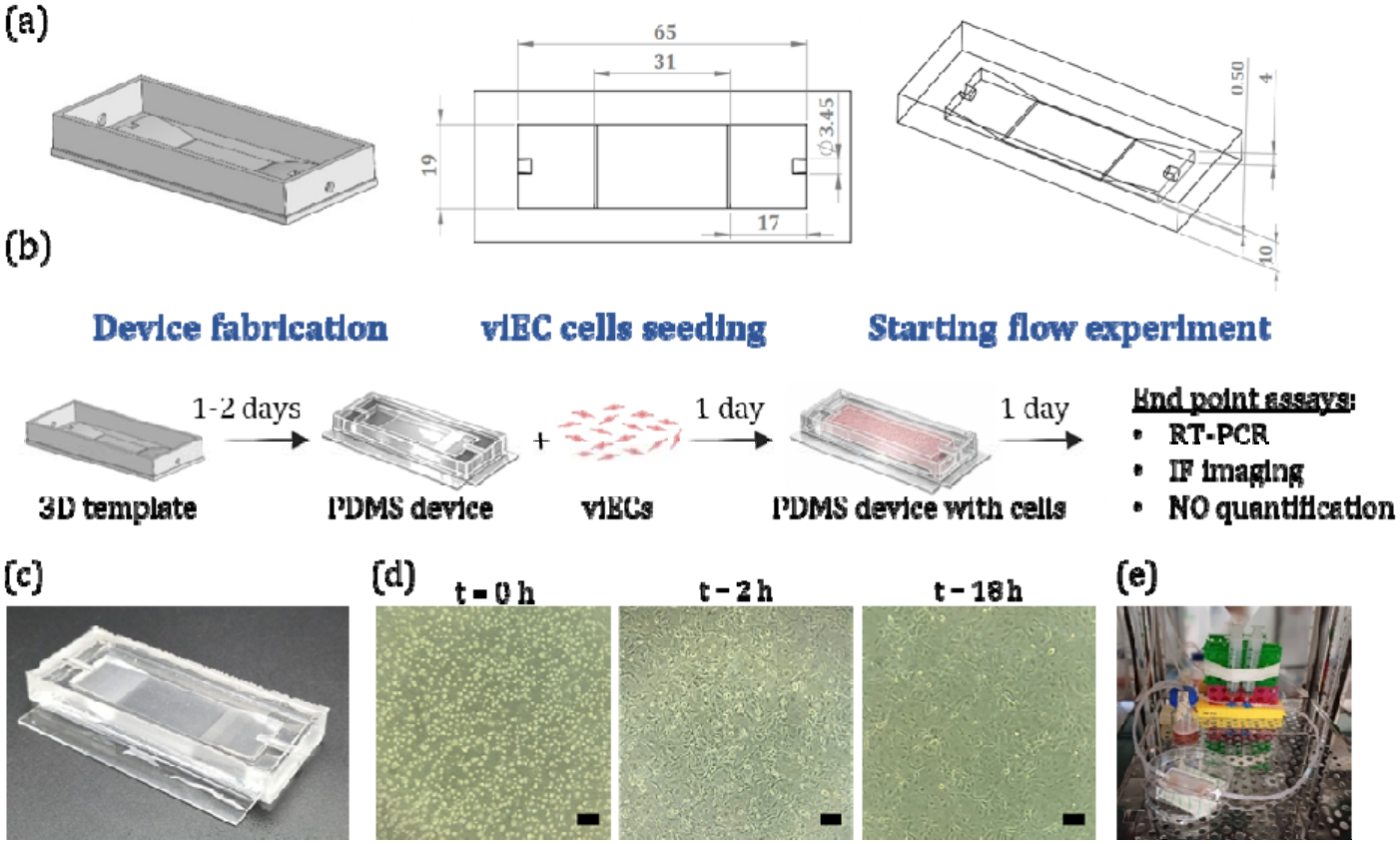
Design of the flow device and experimental pipeline. **(a)** Dimensions of the flow device (mm) **(b)** Schematic illustration of the experimental workflow. **(c)** Photographs of the fully assembled flow device. **(d)** Brightfield images showing the cell seeding process within the flow device from t = 0 h to 18 h post-seeding. Scale bar: 100 μm. **(e)** Flow experimental setup inside the incubator.

One day after cell seeding, the flow experiment was initiated. To mimic blood flow within a vessel, culture medium was perfused through the device using a precision peristaltic pump and tubing, as shown in Figure 2d. The flow rate was gradually increased from mL/min to 52 mL/min over a period of 2 h to prevent cellular shock and detachment At a flow rate of 52 mL/min, corresponding to a physiological shear stress of τ = 12 dyn/cm^2^ (1.2 Pa)^28^, flow was maintained for 24 h, after which the endpoint assays described below were performed.

### Cellular and Molecular Response of viECs to Physiological Shear Stress

To demonstrate the ability to apply controllable physiological shear stress (τ = 12 dyn/cm^2^) under developed laminar flow within the device, and to establish its suitability as a platform for endothelial cell-related preclinical research, we first assessed the response of viECs to shear stress over 24 h Following cell seeding and overnight incubation within the device, the *in vitro* flow model was connected to the perfusion system via a peristaltic pump, as shown in Figure 2d. For each flow device connected to the system, a corresponding static control was maintained using cells from the same passage. following 24 h of developed laminar flow, the device was disconnected from the system and examined under a microscope. Part of the samples were processed for immunofluorescence staining, while others were used for culture medium collection and RNA extraction for further analyses, as presented in Figure 3. Immunofluorescence staining of actin filaments was performed to compare static and flow conditions. As shown in Figure 3a, cells exposed to flow exhibited alignment along the flow direction, whereas cells under static conditions displayed a random, unorganized morphology.

**Figure 3.**
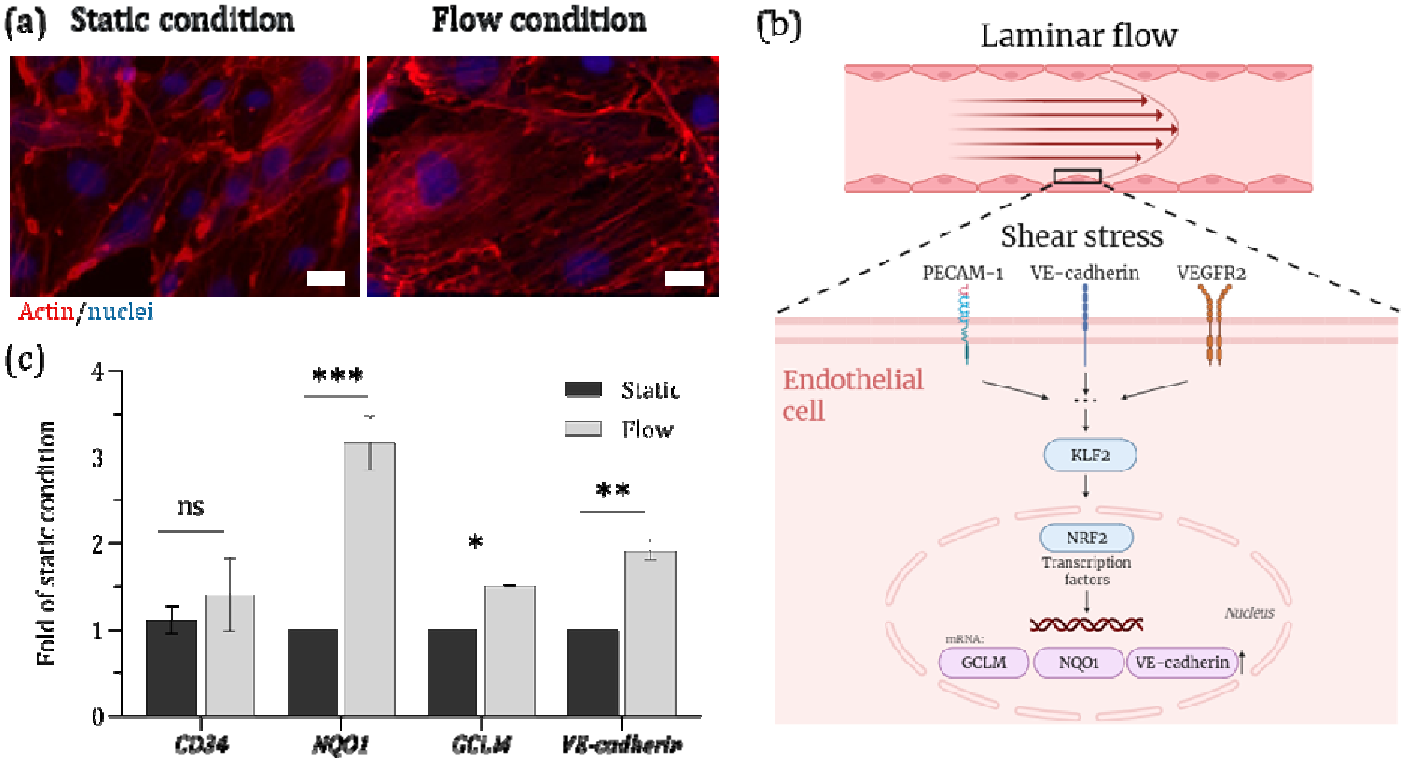
Physiological shear stress induces alignment and flow-responsive gene expression in viECs. (a) Immunofluorescence microscopy of viECs cultured in a flow device: (i) under static conditions; (ii) under flow conditions (24 h at a flow rate of 52 mL/min). scale bar: 50 μm. (b) Schematic illustration showing the effects of laminar flow on gene expression in endothelial cells, including the upregulation of antioxidant genes (*NQO1, GCLM*) and the endothelial marker VE-cadherin. (c) RT-PCR analysis of gene expression of endothelial markers (*CD34, VE-cadherin*) and flow-sensitive genes (*NQO1, GCLM*) in the flow device under static and flow conditions. (* p < 0.05, ** p < 0.005, *** p < 0.001).

To further evaluate the effect of physiological shear stress on viECs at the molecular level, we performed RT-PCR analysis of flow-sensitive genes *NQO1* and *GCLM*, as well as endothelial markers *CD34* and *VE-cadherin*. For the analysis, we used paired static and flow models derived from the same cell passage, with the static condition serving as the control. As schematically illustrated in Figure 3b, under laminar shear stress, endothelial cells sense flow through a mechanosensory complex composed of PECAM-1, VE-cadherin, and VEGFR2^29,30^. This complex transduces mechanical forces into biochemical signals, activating downstream pathways such as KLF2, a zinc-finger transcription factor that regulates endothelial gene expression, and NRF2, a key regulator of the antioxidant response^31–35^. These pathways lead to the upregulation of genes such as *NQO1* and *GCLM*, contributing to the maintenance of the endothelial phenotype and function. When comparing gene expression levels of flow-sensitive genes between flow and static conditions, an upregulation of *NQO1* and *GCLM* was observed. RT-PCR analysis (Figure 3c) indicated that *NQO1* expression was significantly increased under flow conditions, with a mean fold change of 3.16 ± 0.31 and a p-value of 9.7 × 10^-4^, as determined by a paired, two-tailed Student’s *t*-test (N = 4 biological replicates for the static condition and N = 5 for the flow condition). *GCLM* expression was also significantly increased under flow conditions, with a mean fold change of 1.51 ± 0.01 and a p-value of 0.013, as determined by a paired, two-tailed Student’s *t*-test (N = 7 biological replicates for both conditions). These results suggest an increase in the expression levels of flow-sensitive genes in cultures exposed to physiological shear stress compared to static conditions, demonstrating the ability of the *in vitro* flow model to apply shear stress and its utility as an *in vitro* platform for endothelial research.

When examining the expression levels of the endothelial markers *CD34* and *VE-cadherin, CD34* expression did not change significantly between conditions, as determined by a paired, two-tailed Student’s *t*-test (N = 7 biological replicates for the static condition and N = 6 for the flow condition), indicating that the endothelial identity of the viECs was maintained under both conditions. In contrast, *VE-cadherin* expression was significantly increased under flow conditions, with a mean fold change of 1.92 ± 0.12 and a p-value of 8.2 × 10^-3^, as determined by a paired, two-tailed Student’s *t*-test (N = 4 biological replicates for the static condition and N = 5 for the flow condition). This likely reflects their distinct roles, as CD34 is associated with endothelial identity and is not strongly shear-responsive, whereas VE-cadherin is central to adherents junctions and barrier integrity. The increased VE-cadherin expression under laminar shear stress is consistent with enhanced junctional organization and endothelial maturation^29^, likely mediated by mechano-transduction pathways involving the PECAM-1/VE-cadherin/VEGFR2 complex and downstream regulators such as KLF2 and NRF2. Notably, VE-cadherin is not only a structural component of the mechanosensory complex but may also participate in a positive feedback mechanism, whereby its involvement in shear stress sensing contributes to downstream signaling that further promotes its own expression and stabilization, thereby reinforcing endothelial cell-cell junctions under flow conditions. Together, these findings indicate that physiological shear stress promotes functional maturation of viECs while preserving their endothelial identity.

### Nitric Oxide Production in viECs Under Shear Stress

To further validate the physiological relevance of our *in vitro* flow platform and demonstrate its applicability for drug testing, we investigated the effect of laminar flow and statin treatment on nitric oxide (NO) production, comparing static and flow conditions with and without statin. NO is a key endothelial signaling molecule produced by endothelial nitric oxide synthase (eNOS), and its production is strongly enhanced by laminar shear stress and statin treatment (Figure 4a)^36–40^. Previous studies have shown that exposure to shear stress increases both NO production and eNOS expression across different endothelial cell types, supporting its role as a marker of a functional endothelium^41,42^. Due to the short half-life of NO, its production was assessed indirectly by measuring nitrite (NO□□) and nitrate (NO□□) using a Griess-based assay (see Section 2). Atorvastatin a widely prescribed statin^43^, was included due to its broad endothelial effects, including increased NO production, which can potentiate flow-induced signaling^44^. To evaluate this, NO levels were compared across four conditions: static and flow, with and without 5 μM atorvastatin. Statistical significance was assessed using one-way ANOVA followed by the Holm-Šídák’s multiple comparisons test. As shown in Figure 4b, NO levels were significantly higher under flow compared to static conditions, both without atorvastatin (23.53 ± 2. 80 μM vs. 1071.43 ± 35.97 μM, N = 4) and with atorvastatin (22.09 ± 1.74 μM vs. 1299.32 ± 169.23 μM, N = 3). In addition, flow conditions with atorvastatin exhibited significantly higher NO levels compared to flow alone. Overall, these results demonstrate that shear stress is the primary driver of NO production, with atorvastatin further enhancing this effect, supporting the utility of this platform for functional endothelial drug screening.

**Figure 4.**
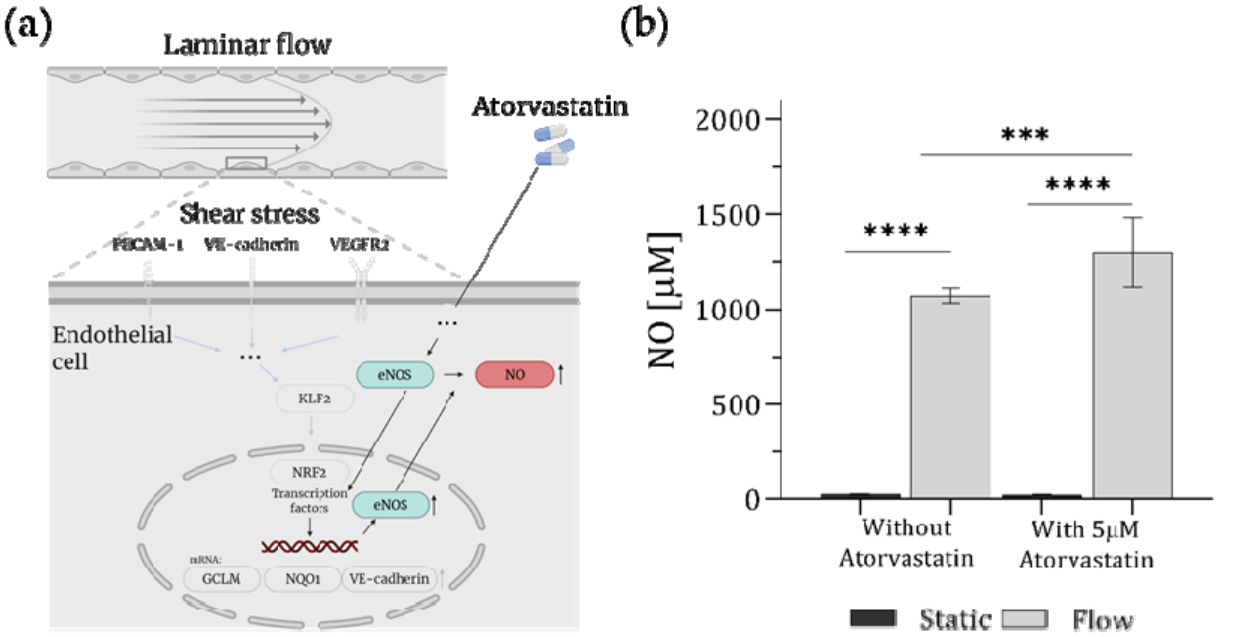
Shear stress and atorvastatin enhance endothelial NO-associated metabolite production in viECs. **(a)** Schematic illustration showing the effects of laminar flow on NO production. **(b)** NO level detection in viECs under flow and static conditions, with and without 5 μM atorvastatin. Statistical analysis was performed using a one-way ANOVA followed by Holm–Šídák’s multiple comparisons test in Prism software version 10 (*** p < 0.001, **** p < 0.0001).

## Conclusions

In this study, we established a robust *in vitro* flow platform that combines human iPSC-derived endothelial cells with a custom-designed PDMS flow device to apply physiological laminar shear stress. viECs were successfully differentiated and validated by morphological, functional, and molecular assays, confirming their endothelial identity and angiogenic capacity. Exposure to physiological shear stress induced key endothelial responses, including cell alignment along the flow direction and upregulation of flow-sensitive genes (*NQO1, GCLM*), demonstrating activation of mechano-transduction pathways. Endothelial identity was preserved under flow conditions, while *VE-cadherin* expression was enhanced, suggesting improved junctional organization and cellular maturation. Shear stress markedly increased nitric oxide (NO) production. This effect was further augmented by atorvastatin treatment, highlighting the combined impact of biomechanical and pharmacological stimuli. Collectively, these findings demonstrate the biological relevance of our accessible *in vitro* flow platform and its utility for vascular biology studies, vascular disease research, drug-response evaluation, and preclinical drug screening.

## Materials and Methods

### Flow Device

#### Device Design and Fabrication

Following a previously established design^28^, the device was designed as a rectangular chamber (65 mm × 18.9 mm) with 3.45 mm radius inlets and outlets for cell seeding and closed-loop media circulation. The cell chamber dimensions (29.38 mm × 18.9 mm) and critical design parameters, including a width-to-height ratio above 20, were maintained from the original design^28^ (Figure 2). These design parameters, together with the applied flow rate, were selected according to the conditions described by Abutaleb and Truskey^28^ to ensure the generation of fully developed laminar flow and the desired physiological shear stress within the cell chamber. The in-house flow device was fabricated using PDMS (SYLGARD, 510018400500) techniques as follows: a negative model of the device was 3D printed in-house via stereolithography (Formlabs, Form 3B) and used as a master template for PDMS casting. PDMS was mixed with a curing agent (Dow Corning) at a 10:1 weight ratio, poured over the template, and cured for 4 hours at approximately 65°C. The cured PDMS was then peeled from the mold and bonded to a glass slide using a thin layer of PDMS, followed by an additional 1-hour baking step to ensure strong adhesion.

#### Cell Seeding Within the Flow Device

Following device fabrication and sterilization, the glass surface was coated with 0.05 mg/ml rat tail Collagen I, using the same procedure as for the T-75 flasks. Approximately 1.2×10^6^ viECs, suspended in 450 μl of medium were seeded into the chamber and incubated overnight before flow experiment.

#### Flow Experiment

Following overnight incubation, the viECs-seeded device was connected to a peristaltic pump (MRC) as previously described^28^. The flow rate was gradually increased from 1 to 52 mL/min over approximately 2.5 h and maintained for 24 h before endpoint analyses. A parallel static device seeded with cells from the same passage served as a control.

#### Atorvastatin Treatment

Atorvastatin (40 mg tablet; 33.07 μmol, MW = 1209 g/mol; Litorva 40, Dexcel Pharma Technologies) was used for drug treatment. A 1 mM stock solution was prepared by dissolving the tablet in sterile PBS and remained stable for up to 24 h. The stock was diluted in complete growth medium immediately before use to a final concentration of 5 μM.

#### Nitric Oxide Assay

Nitric oxide levels were quantified using a Nitric Oxide Assay Kit (Sigma, MAK454-1KT), which measures NO production indirectly via enzymatic reduction of nitrate (NO□□) to nitrite (NO□□), followed by detection using the Griess reaction. The total NO□□ concentration is used as an indicator of NO production. Briefly, upon completion of the flow experiment, approximately 450 μL of culture medium was collected from the flow device and stored at -80°C. Prior to analysis, samples were thawed, and nitric oxide levels were measured according to the manufacturer’s instructions. This approach enables sensitive and quantitative evaluation of NO production in viECs under different conditions.

### Statistical Analysis

For all RT-PCR experiments, a paired two-tailed Student’s *t*-test was used. For NO detection assay, a one-way ANOVA test followed by Holm–Šídák’s multiple comparisons post hoc test was used to determine the level of significance among different experiments. Data are presented as mean, and error bars are presented as the standard deviation, and asterisks indicating significance in the figures correspond to p < 0.05, 0.005, 0.001, and 0.0001 shown as *, **, *** and ****, respectively. Statistical analysis was performed using GraphPad Prism (version 10).

## Supporting information

Figure 1. Differentiation and Functional Validation of iPSC-derived viECs Figure 2. Design of the flow device and experimental pipeline. Figure 3. Phy

## Supplementary Materials

The following supporting information can be downloaded at: https://www…, Figure S1: xxx ; Table S1: Primer sequences used in real-time PCR;

## Author Contributions

S.E-K. and A.A.S. conceived of the study. S.E-K. designed and performed the experiments, acquired the confocal images, analyzed and visualized the data. S.S-F. performed the differentiation of the viECs, and contributed to the design of the study. S.E-K. and A.A. acquired the RT-PCR experiments, fabricated the devices, preformed the tissue culture work, and conducted the NO detection kit. A.G-P and R.I. assisted with the viECs differentiation and RT-PCR. R.L contributed to the design of the study. S.E-K., S.S-F and A.A-S. wrote the manuscript. All authors reviewed and edited the manuscript. A.A-S. supervised the project and secured funding.

## Abbreviations

The following abbreviations are used in this manuscript:

PDMS: polydimethylsiloxane
viEC: vascular-induced endothelial cells
iPSC: Induced pluri-potent stem cells
NO: nitric oxide
2D: two-dimensional
3D: three-dimensional
CFD: computational fluid dynamics
iPSC-ECs: human induced pluripotent stem cell-derived endothelial cells
RT-PCR: Real-time PCR

