## Supplementary material for "An Accessible PDMS-Based iPSC-Derived Endothelial Flow Platform for Evaluating Vascular Responses Under Physiological Shear Stress": Figure 1. Differentiation and Functional Validation of iPSC-derived viECs Figure 2. Design of the flow device and experimental pipeline. Figure 3. Phy

***Supplementary information***

Shani Elias-Kirma^*1,2^, Shir Shapiro-Filin^*1^, Abeer Abbasi^1^, Rose Ibraheem^1^, Adele Goldman-Pinkovich^1^, Rotem Lapidot^2,3^, Arbel Artzy-Schnirman^1^.

^1^*Applied Medical Technologies Research Center (MATRiC),* *Division of Research and Innovation,*

*Rambam Health Care Campus, Haifa, 3109601, Israel*

^2^*Division of Pediatric Infectious Diseases, Rambam Health Care Campus, Haifa, Israel; Faculty of Medicine, Technion - Israel Institute of Technology, Haifa, Israel*

^3^*Division of Pediatric Infectious Diseases, Boston Medical Center, Massachusetts, USA; Boston University Chobanian & Avedisian School of Medicine, Boston, Massachusetts, United States.*

*Contributed equally

Cell Culture

iPSCs Maintenance

Human induced pluripotent stem cells (iPSCs) reprogrammed from healthy donor fibroblasts were kindly provided by Prof. Lior Gepstein’s laboratory (Technion, Israel) and maintained according to established protocols^1^. Cells were cultured in mTeSR medium (STEMCELL Technologies, 85850) on 6-well plates (Nunc, 3516) coated with Cultrex RGF Basement Membrane Extract (R&D Systems, 3433-010-01) diluted 1:200 in RPMI-1640 (Sigma-Aldrich, R8758). Cells were routinely passaged at approximately 85% confluence and maintained up to passage 30, provided that typical pluripotent morphology was preserved and no spontaneous differentiation was observed. Cell detachment was performed by incubation with 0.5 mM EDTA in PBS (1 mL/well) for 7 minutes, followed by gentle pipetting in mTeSR medium. ROCK inhibitor Y-27632 (R&D Systems, 1254/10) was added at a final concentration of 10 µM for the first 24 hr after passaging. Pluripotency was periodically confirmed by RT-PCR analysis of Yamanaka transcription factors (Oct3/4, Sox2, c-Myc, and Klf4)^2^, (see Supporting Data for details). Cells were incubated at 37°C in a humidified atmosphere containing 5% CO_2_. Cell cultures were routinely screened for mycoplasma using a PCR-based kit (MycoBlue, Vazyme, D101), and only mycoplasma-free cells were used.

viECs Differentiation

Vascular induced endothelial cells (viECs) were differentiated from iPSCs using a 7-day small-molecule-based differentiation protocol adapted from Abutaleb and Truske^3^. iPSCs were cultured as described above until recovery from cryopreservation and reached 60-80% confluence within 3 days; recovery typically occurred within two passages. On Day 0, cells were dissociated and seeded at 3.5×10⁶ cells per T-75 flask pre-coated with Matrigel (Corning, 354277), diluted 1:200 in RPMI-1640 medium. On Day 1, lateral mesoderm induction was initiated by replacing the medium with N2B27 supplemented with 8 µM CHIR99021 (Cayman Chemical, 13122) and 25 ng/ml BMP4 (PeproTech, 120-05ET). Cells were maintained in this medium for 72 hr. 2-mercaptoethanol was omitted due to cytotoxic effects observed during preliminary optimization. On Day 4, endothelial induction was initiated by switching to complete StemPro-34 medium (Thermo Fisher Scientific, 10639011) supplemented with 200 ng/ml VEGF165 (PeproTech, 100-20-100UG) and 2 μM forskolin (Abcam, ab120058). Medium was changed every other day, and conditioned medium was collected. On day 7, differentiated cultures were enriched for CD31⁺/CD144⁺ endothelial cells by magnetic-activated cell sorting (MACS). Cells were dissociated with Accutase (Innovative Cell Technologies, AT104) and incubated sequentially with Fc-blocking buffer, anti-CD31 microbeads (Miltenyi Biotec, 130-091-93), and anti-CD144 microbeads (Miltenyi Biotec, 130-097-857). Labeled cells were washed with conditioned medium supplemented with 2 µg/ml heparin (Sigma-Aldrich, H3149) and 1% penicillin–streptomycin (Gibco, 15140-122), and CD31⁺/CD144⁺ cells were isolated using LS separation columns (Miltenyi Biotec, 130-042-401). Sorted viECs were seeded at 25,000 cells/cm² into T-75 flasks coated with 0.05 mg/ml rat tail Collagen I (Corning, 354236) in 0.02 M acetic acid for 1 h at room temperature, followed by PBS washing. Cells were allowed to recover for 24 h before transitioning to viEC maintenance medium (Gibco, StemPro-34 SFM).

viECs Maintenance

viECs were maintained in viEC medium according to the STAR protocol, supplemented with 50 ng/ml recombinant human VEGF165 (PeproTech, 100-20-100UG) and 2 µg/ml heparin (Sigma-Aldrich, H3149). Medium was replaced every other day and further supplemented with 10 μM TGF-β inhibitor SB431542 (STEMCELL Technologies, 72234). Cells were passaged at 80-90% confluence using Accutase (Innovative Cell Technologies, AT104) and reseeded onto collagen-coated vessels at a density of 25,000 cells/cm². viECs were used for experiments at passages 1-5 to minimize senescence-associated morphological changes.

Tube Formation Assay

The angiogenic capacity of viECs was assessed using a Matrigel-based tube formation assay. A 96-well plate (Corning, 3596) was coated with 50 µL of Matrigel/well and incubated at 37°C, 5% CO_2_, for 1 h. Next, 25,000 viECs were seeded/well and incubated overnight without media replacement. Tube network formation was visualized by immunofluorescence imaging.

RNA Extraction and RT-PCR

Total RNA was extracted using the Hybrid-R RNA extraction kit (GeneAll, 305-101) and treated with DNase (Promega, M610A) to remove residual genomic DNA. RNA concentration and purity were assessed using a NanoDrop One spectrophotometer (Thermo Scientific). Complementary DNA (cDNA) was synthesized using the UltraScript cDNA Synthesis Kit (PCRBioSystems, PB30.11-10), and RT-PCR was performed using the qPCRBIO SyGreen Blue Mix Lo-ROX kit (PCRBioSystems, PB20.15-05). Amplification conditions were 95°C for 2 min, followed by 40 cycles of 95°C for 5 s and 60°C for 30 s. Melting curve analysis was performed from 65°C to 95°C in 0.5°C increments every 5 s.

In all RT-PCR experiments, GAPDH was used as the housekeeping gene, and relative gene expression was calculated using the ΔΔCT method. For viEC marker analysis (*CD34* and *VE-cadherin*), fold change was calculated relative to iPSC expression levels. For flow experiments, gene expression under flow was compared with static controls using cells from the same passage. Primer sequences used in this study are listed in Table S1 in the Supplementary Materials and were taken from previously published sources for *NQO1* and *GCLM*^4^, *CD34*, *VE-cadherin* and *GAPDH*^5^*.*

Imaging

Fluorescence Microscopy

Following fixation using 4% PFA, cells were permeabilized with 0.05% Triton X-100 (Sigma-Aldrich, T8787) for 3 min at RT. For F-actin staining, cells were incubated with Phalloidin Alexa Fluor 568 (ThermoFisher scientific, A12380) diluted 1:200 in PBS for 1 h at RT. Nuclei were stained with DAPI (ThermoFisher Scientific, D1306) diluted 1:400 in PBS for 5 min at RT. Cells were washed three times with PBS after each step. Fluorescence images were acquired using a spinning-disk confocal microscope (Nikon Eclipse Ti, Yokogawa, Japan).
